# Persistent Mitochondrial Dysfunction and Non-Productive Angiogenesis in Human Heart Failure Endothelial Cells

**DOI:** 10.64898/2026.12.04.771533

**Authors:** Filip Rolski, Gino A Bonazza, Iga Walczak, Ellen Kossmann, Magdalena Narajczyk, Małgorzata Kapusta, Marta Oknińska, Bhola Shankar Pradhan, Anna Dobosz, Oliwia Łuniewska, Bozhena Luniv, Gabriela Kania, Przemysław Leszek, Przemysław Błyszczuk, Barbara Kutryb-Zając, Michał Mączewski

## Abstract

**Background:** Coronary microvascular dysfunction contributes to heart failure with reduced ejection fraction (HFrEF), yet the intrinsic phenotype of human coronary microvascular endothelial cells remains poorly characterized.

**Methods and Results:** Primary human coronary microvascular endothelial cells (MCECs) were isolated from explanted HFrEF hearts (n=18) and non-failing donor myocardium (n=12). Endothelial phenotypes were investigated using functional assays, bulk RNA sequencing, mitochondrial analyses, engineered cardiac microtissues, and histological validation. Findings were integrated with human single-nucleus RNA sequencing datasets and plasma proteomics.

Single-nucleus transcriptomic analyses demonstrated expansion of activated endothelial populations and suppression of mitochondrial and oxidative phosphorylation pathways in HFrEF. Plasma proteomics revealed increased circulating markers of endothelial activation and angiogenic remodeling. Bulk RNA sequencing of isolated MCECs identified enrichment of cell-cycle and proliferative pathways together with dysregulation of angiogenic signaling. Functionally, HFrEF-derived MCECs exhibited increased proliferation and tube formation, impaired nitric oxide bioavailability, increased mitochondrial oxidative stress, reduced mitochondrial DNA abundance, altered mitochondrial ultrastructure, and impaired oxidative phosphorylation. These abnormalities were accompanied by reduced endothelial persistence in engineered cardiac microtissues. In failing myocardium, capillary density was reduced. Single-nucleus transcriptomic analyses further demonstrated increased vessel destabilization signatures across multiple endothelial subpopulations, whereas tip-cell programs were largely preserved. Transcription factor activity analyses identified suppression of PPARGC1A-, RXRA-, PPARA-, and SOX17-associated metabolic programs that correlated with reduced endothelial aerobic respiration.

**Conclusions:** Human HFrEF is associated with a persistent endothelial phenotype characterized by mitochondrial dysfunction, vessel destabilization, endothelial attrition, and non-productive angiogenesis. These findings identify endothelial mitochondrial remodeling as a previously underrecognized component of HFrEF pathophysiology and a potential therapeutic target for preservation of the coronary microcirculation.

## Introduction

Heart failure with reduced ejection fraction (HFrEF) remains a leading cause of morbidity and mortality worldwide despite substantial advances in pharmacological and device-based therapies. Although cardiomyocyte dysfunction and maladaptive remodeling have historically been considered central drivers of HFrEF progression, increasing evidence indicates that vascular dysfunction, particularly at the level of the coronary microcirculation, is a critical determinant of myocardial injury, impaired perfusion, and adverse cardiac remodeling ^1,2^.

The coronary endothelium plays a fundamental role in maintaining cardiac homeostasis. Endothelial cells dynamically regulate vascular tone, myocardial perfusion, permeability, thrombosis, inflammation, leukocyte trafficking, oxidative stress responses, and paracrine communication with cardiomyocytes, fibroblasts, and immune cells ^3–5^. Impaired endothelial-dependent vasodilation, reduced nitric oxide bioavailability, enhanced oxidative stress, and inflammatory activation within the coronary microcirculation can directly compromise myocardial energetics and contribute to progressive ventricular dysfunction ^6,7^.

Coronary endothelial dysfunction has been extensively studied in epicardial coronary arteries and macrovascular endothelial cells in the setting of cardiovascular disease and heart failure (HF) ^8^. Clinical and experimental studies have demonstrated impaired endothelial-dependent vasomotor responses, altered nitric oxide signaling, increased oxidative stress, and pro-inflammatory phenotypic remodeling in patients with HF ^7,9^. However, despite growing recognition of the importance of coronary microvascular dysfunction in HF, direct investigation of the human coronary microvascular endothelium has remained limited. Most mechanistic insights have been derived from animal models, indirect physiological measurements, circulating biomarkers, or studies using non-cardiac endothelial cells ^10^. Recent single-cell transcriptomic studies have improved characterization of endothelial heterogeneity within the human heart; however, studies of primary human coronary microvascular endothelial cells from failing hearts remain scarce^11,12^. Comparative analyses of endothelial cells derived from HFrEF and non-failing donor myocardium under controlled ex vivo conditions are particularly limited.

To address this unmet need, we established a unique biobank of primary human coronary microvascular endothelial cells isolated from explanted failing HFrEF hearts and non-failing donor hearts. Using freshly isolated and early-passage primary cultures, we sought to characterize disease-associated endothelial phenotypes in the human coronary microcirculation. By directly comparing endothelial cells derived from failing and healthy human myocardium, our study provides a rare opportunity to investigate intrinsic microvascular endothelial alterations in HFrEF at the cellular level, supported by multi-omics data.

## Methods (Short version)

The study complies with the *Declaration of Helsinki.* The local ethics committee has approved the research protocol (No. IK.NPIA.0021.28.2026/23) and informed consent has been obtained from each study subject. All data generated or analyzed during this study are included in this published article and its supplementary information files.

### Patient population

Explanted hearts were harvested from 18 patients with end-stage HF with reduced ejection fraction undergoing orthotopic heart transplantation (for characteristics see Table 1). Twelve healthy hearts, disqualified from transplantation due to non-cardiac causes, were used as controls. Peripheral blood samples were collected from an independent cohort of 73 patients with end-stage HFrEF undergoing left ventricular assist device implantation and 17 healthy controls, as previously described ^13^.

**Table 1.**
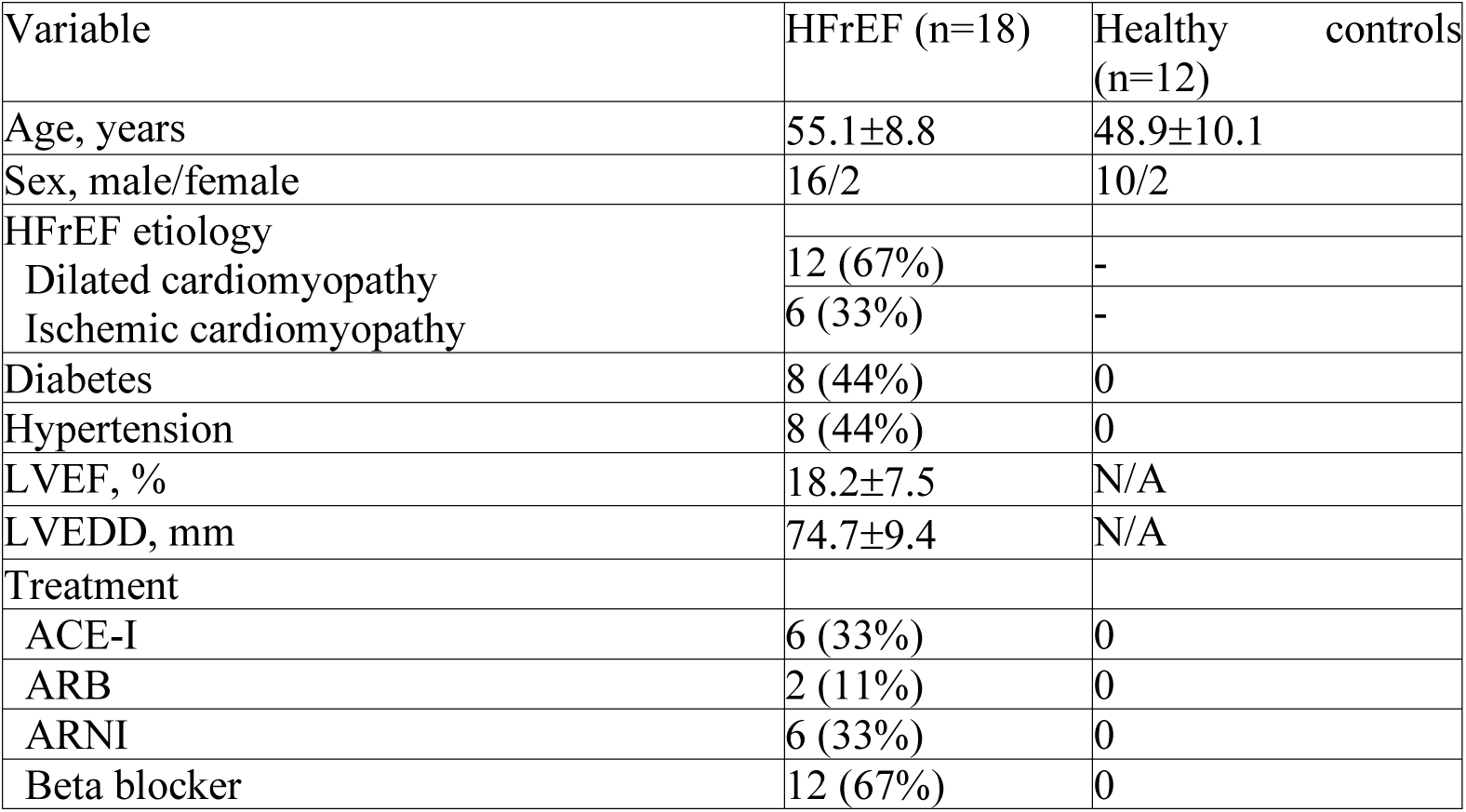
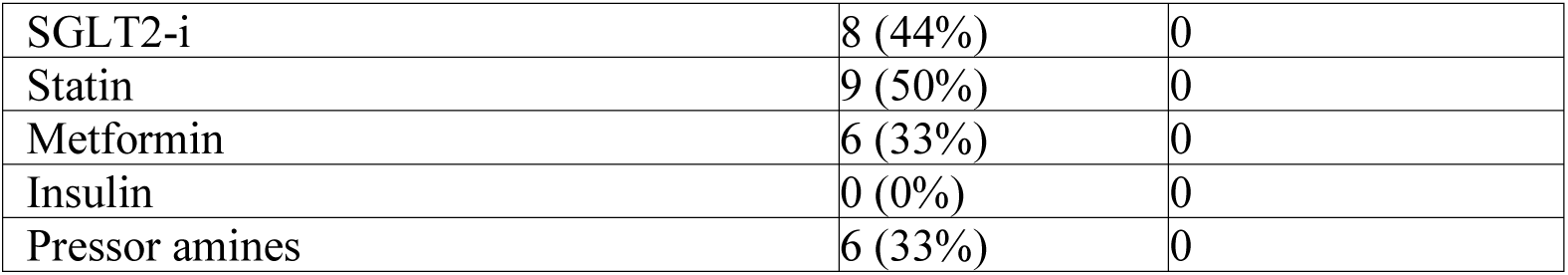
Demographic and clinical characteristics of the heart donors.

| Variable | HFrEF (n=18) | Healthy controls (n=12) |
|---|---|---|
| Age, years | 55.1±8.8 | 48.9±10.1 |
| Sex, male/female | 16/2 | 10/2 |
| HFrEF etiology<br>Dilated cardiomyopathy<br>Ischemic cardiomyopathy |  |  |
|  | 12 (67%) | - |
|  | 6 (33%) | - |
| Diabetes | 8 (44%) | 0 |
| Hypertension | 8 (44%) | 0 |
| LVEF, % | 18.2±7.5 | N/A |
| LVEDD, mm | 74.7±9.4 | N/A |
| Treatment |  |  |
| ACE-I | 6 (33%) | 0 |
| ARB | 2 (11%) | 0 |
| ARNI | 6 (33%) | 0 |
| Beta blocker | 12 (67%) | 0 |
| SGLT2-i | 8 (44%) | 0 |
| Statin | 9 (50%) | 0 |
| Metformin | 6 (33%) | 0 |
| Insulin | 0 (0%) | 0 |
| Pressor amines | 6 (33%) | 0 |

### Isolation and culture of human cardiac microvascular endothelial cells

Human MCECs were isolated from left ventricular myocardium as previously described with minor modifications. Briefly, myocardial tissue was enzymatically dissociated using collagenase-based digestion. Isolated endothelial fragments and cells were cultured in endothelial growth medium under standard cell culture conditions (37°C, 5% CO₂). Expanded cells were subjected to magnetic cell-sorting using CD31-conjugated microbeads. Cells on passage 3 were used for experiments. Endothelial identity was verified by immunofluorescence staining for CD31 and von Willebrand factor (vWF).

### Single-nucleus RNA sequencing analysis

Previously published human cardiac single-nucleus RNA sequencing datasets from Koenig et al. and Reichart et al. were reanalyzed, restricting the analysis to left ventricular samples from healthy controls and patients with heart failure and retaining vascular endothelial nuclei based on the original study annotations. Quality control of individual nuclei had already been performed in the original studies and was not repeated. Endothelial raw counts were aggregated into sample pseudobulk profiles and differential expression was analyzed using edgeR with adjustment for age, sex, and dataset. Gene set enrichment analysis was performed on ranked differential expression results using Gene Ontology terms. Gene signature scores for angiogenesis, aerobic respiration, S phase, and G2/M phase were calculated from predefined gene sets using mean row-scaled logCPM expression. For endothelial subclustering, cells were normalized separately by sample using SCTransform and integrated using Harmony with correction for sample and dataset.

### Bulk RNA sequencing

Total RNA was isolated from cultured MCECs using standard RNA extraction protocols. RNA quantity and quality were assessed prior to sequencing. Library preparation, next-generation sequencing, and initial quality control were performed by Novogene Co., Ltd. (Cambridge, UK). Sequencing libraries were generated using poly(A) enrichment and subjected to paired-end RNA sequencing on an Illumina platform.

Differential expression and pathway enrichment analyses were performed using standard bioinformatic pipelines.

### Immunofluorescence and confocal microscopy

Immunofluorescence was performed using standard procedures.

### Tube formation assay

Endothelial angiogenic capacity was assessed using Geltrex. MCECs were seeded Geltrex-coated plates under basal conditions or following TNF-α stimulation. Capillary-like network formation was imaged after incubation and quantified using ImageJ.

### Cell proliferation and viability assays

Cell proliferation was assessed using the CyQUANT Cell Proliferation Assay, while metabolic activity was evaluated using the CyQUANT MTT Cell Viability Assay. Cell viability, apoptosis, and cell death were additionally assessed using Annexin V and DAPI staining followed by flow cytometry.

### Reactive oxygen species and nitric oxide measurements

Total intracellular ROS levels were assessed using H₂DCFDA and CellROX Deep Red staining, while mitochondrial superoxide production was measured using MitoSOX Red. Fluorescence signals were quantified by flow cytometry. Mitochondrial membrane potential was evaluated using JC-1 staining. Fluorescence signals were quantified by flow cytometry. Nitrite levels in culture media were measured using gas-phase chemiluminescence following stimulation with acetylcholine.

### Western blot analysis

Protein lysates were prepared from cultured endothelial cells using RIPA buffer containing protease and phosphatase inhibitors. Equal amounts of protein were separated by SDS-PAGE and transferred to PVDF membranes. Membranes were incubated with antibodies against NOX2, NOX4, p47phox, phosphorylated p47phox, SOD1, eNOS, phospho-eNOS Ser1177, phospho-eNOS Thr495, TFAM, and PGC1α. Protein bands were visualized using chemiluminescence and quantified by densitometry. GAPDH served as a loading control.

### Transmission electron microscopy

MCECs were fixed with glutaraldehyde, post-fixed with osmium tetroxide, embedded in epoxy resin, and processed for transmission electron microscopy. Ultrathin sections were stained with uranyl acetate and lead citrate and examined using a Tecnai Spirit BioTWIN transmission electron microscope (FEI).

### Confocal imaging of mitochondria

MCECs were stained for TOM20, F-actin, and nuclei and imaged using a Leica confocal microscope. TOM20 fluorescence intensity was quantified in Fiji/ImageJ.

### Mitochondrial DNA quantification

Total DNA was isolated from endothelial cells, and relative mtDNA content was determined by quantitative PCR using mitochondrial and nuclear gene targets. Relative mitochondrial DNA content was calculated using comparative Ct analysis.

### Extracellular flux analysis

Mitochondrial respiration and glycolytic activity were assessed using Seahorse extracellular flux analysis. Oxygen consumption rate (OCR) and extracellular acidification rate (ECAR) were measured under basal conditions and following sequential administration of oligomycin, FCCP, and rotenone/antimycin A. Parameters including basal respiration, ATP-linked respiration, maximal respiration, spare respiratory capacity, glycolysis, and glycolytic reserve were calculated according to manufacturer guidelines.

### Mitochondrial fuel utilization assay

Mitochondrial substrate utilization was assessed using the Seahorse XF Mito Fuel Flex Test Kit (Agilent Technologies). Oxygen consumption rate (OCR) was measured following sequential injections of UK5099 (2.0 μM), BPTES (3.0 μM), and etomoxir (4.0 μM) to assess glucose, glutamine, and fatty acid oxidation pathways, respectively. Fuel dependency and oxidation capacity were calculated according to the manufacturer’s instructions, and OCR values were normalized to total protein content.

### Quantification of adenine nucleotides and NAD metabolites

Intracellular adenine nucleotides and NAD metabolites were quantified by HPLC.

### Plasma proteomic analysis

Plasma proteomics was performed using the Olink proximity extension assay platform.

### Human cardiac microtissues

Three-dimensional cardiac microtissues were generated using hiPSC-derived cardiomyocytes, human foetal fibroblasts and primary MCECs. Microtissues were cultured under standard conditions and analyzed by immunohistochemistry for endothelial integration and vascular organization. Myocardial microtissue sections were stained using antibodies against endothelial marker CD31. Capillary density and endothelial coverage were quantified in healthy and HFrEF myocardial samples.

### Statistical analysis

Data are presented as mean ± SEM unless otherwise indicated. Statistical analyses were performed using Student’s t-test, Mann–Whitney U test, one-way ANOVA, or two-way ANOVA with appropriate post hoc testing as indicated. Correlations were assessed using Pearson or Spearman analyses where appropriate. A two-sided P value < 0.05 was considered statistically significant. Endothelial functional phenotype was quantified using a composite index derived from principal component analysis (PCA) of cellular functional assays (MitoSOX, ROS production, angiogenesis, early apoptosis, and viability), with missing data handled using probabilistic PCA imputation.

### Code availability

R code used for the transcriptomic analyses is publicly available at https://github.com/GinoBonazza/Microvascular_endothelial_dysfunction_HFrEF_transcriptomics

***A detailed description of all experimental procedures is provided in the Supplemental Material*.**

## Results

### 2. Cardiac endothelial transcriptomic remodeling in HFrEF

To characterize MCEC alterations associated with HFrEF in vivo, we analyzed a publicly available human cardiac snRNA-seq datasets and performed plasma proteomic profiling in an independent cohort of patients with advanced HFrEF. To assess the compatibility of the two snRNA-seq datasets for joint analysis, we evaluated their integration using UMAP visualization, compared sample-level technical characteristics, and examined endothelial cell-state distributions across datasets and disease groups (**Supplementary Fig. 1**).

Endothelial cell clustering identified multiple endothelial subpopulations, including capillary, arterial, venous, inflammatory, activated and interferon-responsive endothelial cell subsets (**Fig. 1A,B**). Differential expression analysis comparing HFrEF and healthy samples across all endothelial cells demonstrated extensive transcriptional remodeling (**Fig. 1C**).

**Figure 1.**
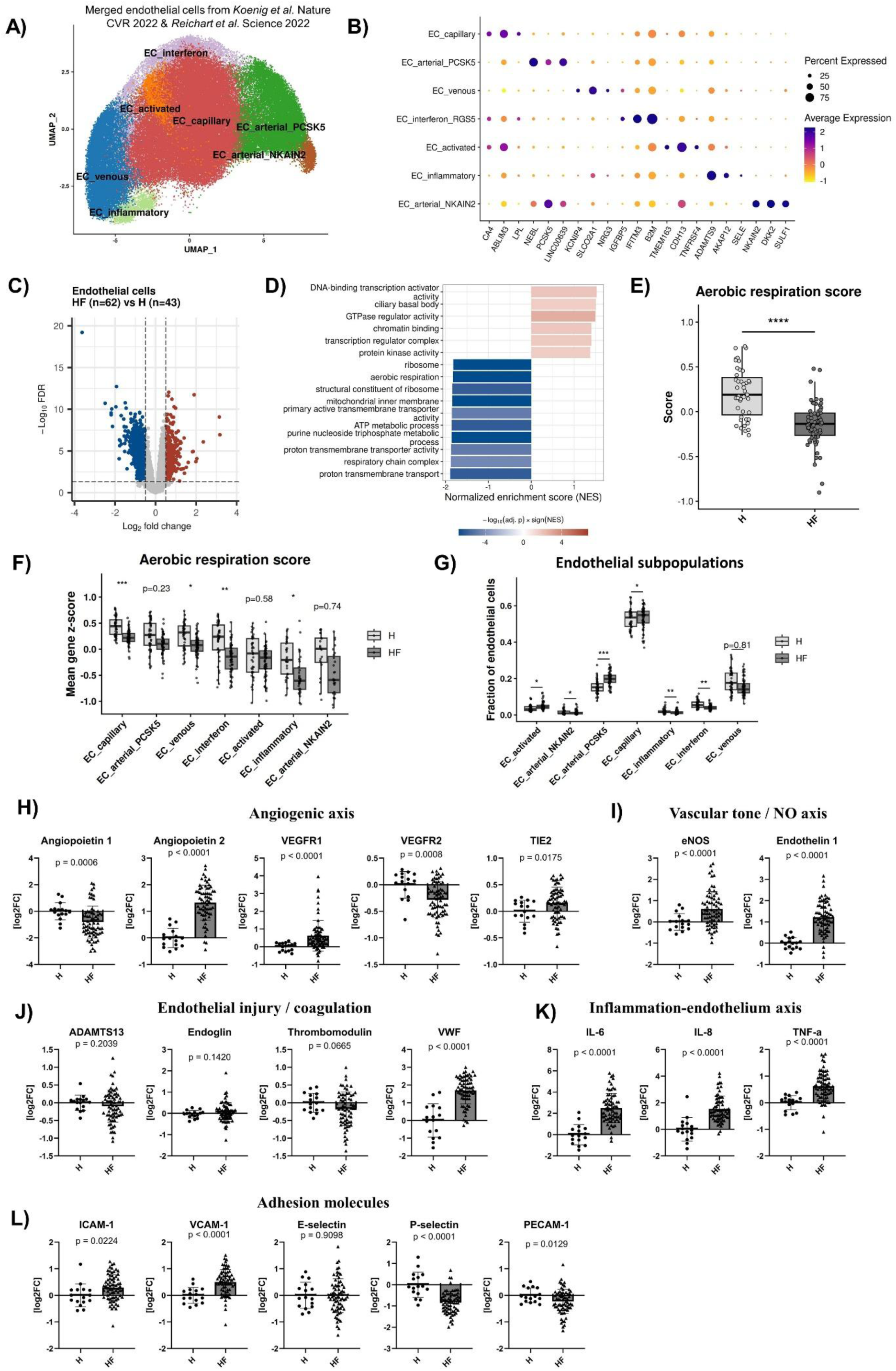
Single-nucleus RNA-seq and plasma proteomics reveal endothelial alterations in heart failure (HF). **(A)** UMAP visualization of endothelial cells derived from cardiac tissue of healthy (H, n = 43) and heart failure patients (HF, n = 62), showing distinct endothelial subpopulations (EC_capillary, EC_arterial_PCSK5, EC_arterial_NKAIN2, EC_venous, EC_inflammatory, EC_activated, EC_interferon). **(B)** Dot plot showing expression of canonical marker genes across endothelial subpopulations. Dot color represents average expression level, and dot size indicates the percentage of cells expressing the gene. **(C)** Volcano plot of differential gene expression in endothelial cells comparing HF vs H. Differential expression was assessed using linear models adjusted for age, sex, and dataset. The x-axis shows log₂ fold change and the y-axis shows −log₁₀(FDR). **(D)** Gene set enrichment analysis of differentially expressed genes in HF vs H endothelial cells. Bars represent normalized enrichment scores (NES) for significantly enriched pathways. **(E)** Aerobic respiration gene signature score in endothelial cells comparing H and HF. HF samples show reduced aerobic respiration. Statistical comparisons were performed using linear models adjusted for age, sex, and dataset. **(F)** Aerobic respiration gene signature scores stratified by endothelial subpopulation in H vs HF. P values were calculated using linear models adjusted for age, sex, and dataset. **(G)** Proportion of endothelial subpopulations in H vs HF samples. Differences were assessed using linear models adjusted for age, sex, and dataset. For panels **(E–G)** and all snRNA-seq analyses (**A–G**), p values were adjusted within each gene set. **(H–L)** Plasma protein levels (OLINK) across functional axes: angiogenesis (**H**), vascular tone/NO (**I**), endothelial injury/coagulation (**J**), inflammation (**K**), and adhesion (**L**). Statistics were calculated using Student’s t-test.

Gene ontology enrichment analysis revealed that HF endothelial cells show significant suppression of pathways related to mitochondrial structure and function, including aerobic respiration, oxidative phosphorylation, and mitochondrial membrane organization, and activation of pathways associated with transcriptional activity and cellular stress responses (**Fig. 1D**). Consistent with these findings, endothelial cells from HFrEF hearts exhibited significantly lower aerobic respiration gene signature scores compared with controls (**Fig. 1E**). This reduction was most pronounced in capillary, activated and inflammatory endothelial subpopulations, indicating widespread impairment of mitochondrial programs across the endothelial compartment (**Fig. 1F**). Analysis of endothelial population dynamics demonstrated remodeling of endothelial subpopulations in HFrEF, evidenced by a modest expansion of activated endothelial cells, arterial and capillary endothelial cells (**Fig. 1G**).

These findings demonstrate extensive endothelial transcriptomic remodeling in HFrEF, characterized by suppression of mitochondrial and oxidative phosphorylation programs and expansion of activated endothelial populations.

### 3. Plasma proteomics reveals systemic signatures of endothelial activation and angiogenic dysregulation in HFrEF

To determine whether endothelial alterations observed in cardiac tissue were reflected systemically, we performed plasma proteomic profiling in an independent cohort of patients with end-stage HFrEF and healthy controls, which has been described previously ^13^. HFrEF patients exhibited decreased levels of angiopoietin-1 (ANGPT1) increased circulating levels of angiopoietin-2 (ANGPT2), together with increased FLT1 (VEGFR1) and reduced KDR (VEGFR2), suggesting dysregulation of angiogenic signaling (**Fig. 1H**). Markers associated with impaired endothelial nitric oxide signaling and vasomotor regulation were also altered, including increased endothelin-1 and circulating eNOS in (**Fig. 1I**). In addition, HFrEF was associated with evidence of endothelial injury and inflammation, reflected by increased von Willebrand factor (VWF), vascular cell adhesion molecule-1 (VCAM1), interleukin-6 (IL-6), interleukin 8 (IL-8) tumour necrosis factor α (TNF-α) (**Fig. 1J–L**). Increased plasma abundance of adhesion molecules, including ICAM1 and VCAM1, further supported a pro-inflammatory endothelial phenotype (**Fig. 1L**).

Taken together, cardiac endothelial transcriptomics and plasma proteomics independently identified mitochondrial remodeling, endothelial activation, altered angiogenic signaling, and impaired nitric oxide-related pathways as prominent features of HFrEF. These observations provided the rationale for subsequent mechanistic studies in patient-derived MCECs.

### 4. Patient-derived MCECs retain endothelial identity and reveal persistent disease-associated remodeling

**Table 1** presents the basic demographic and disease-related characteristics of the HFrEF population and healthy controls from whom left ventricular MCECs were isolated. HFrEF patients had end-stage disease, severely impaired left ventricular ejection fraction and received guideline directed pharmacotherapy.

Prior to in vitro analyses, 6 isolated cardiac MCEC cell lines from healthy and HF hearts were morphologically and phenotypically characterized. Following enzymatic tissue dissociation and magnetic CD31-based enrichment, endothelial cells migrated from isolated microvascular fragments, formed characteristic cobblestone-like colonies, and expanded in culture (**Supplementary Fig. 2A–C**). Endothelial identity was confirmed on passage 3 by immunofluorescence staining demonstrating robust expression of the endothelial markers CD31 and von Willebrand factor (**Supplementary Fig. 2D–F**).

To investigate disease-associated molecular alterations, bulk RNA sequencing was performed in MCECs isolated from healthy donor (n = 8) and HFrEF (n = 8) hearts. Principal component analysis demonstrated clear separation of healthy and HFrEF samples, indicating distinct global transcriptional profiles (**Fig. 2A**). Differential expression analysis identified numerous genes that were significantly upregulated or downregulated in HFrEF MCECs compared with healthy controls (**Fig. 2B,C**).

**Figure 2.**
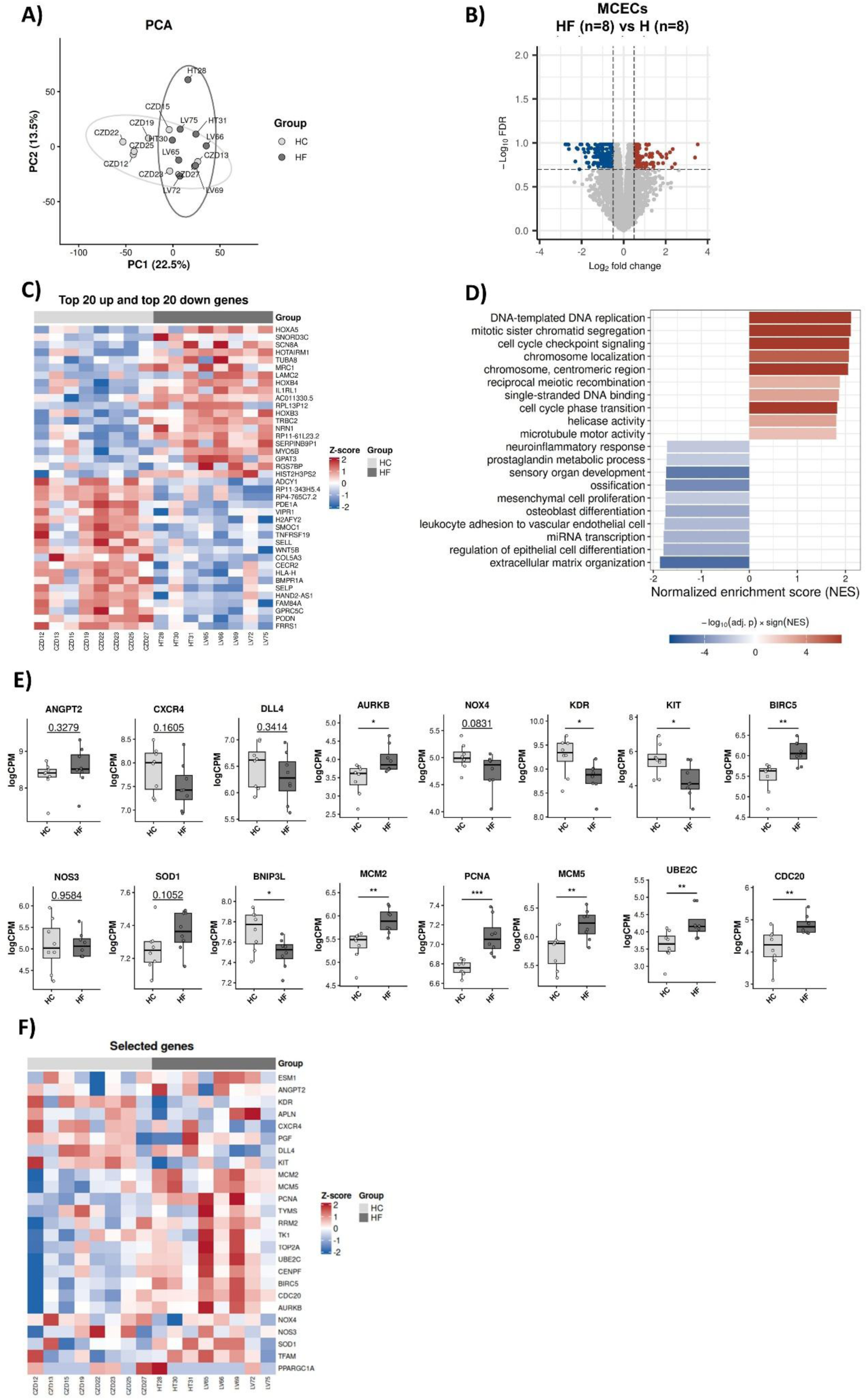
Bulk RNA sequencing reveals proliferative activation and remodeling of angiogenic and mitochondrial pathways in HFrEF microvascular cardiac endothelial cells. **(A)** Principal component analysis (PCA) demonstrating segregation of MCECs isolated from healthy control (HC, n = 8) and HFrEF hearts (HF, n = 8) based on global transcriptomic profiles. **(B)** Volcano plot showing differentially expressed genes in HFrEF versus healthy MCECs. Colored dots indicate genes meeting the predefined significance threshold. **(C)** Heatmap of the top 20 upregulated and top 20 downregulated genes in HFrEF MCECs relative to healthy controls. Gene expression values are displayed as Z-scores. **(D)** Gene set enrichment analysis (GSEA) of differentially expressed genes. Upregulated pathways were predominantly associated with DNA replication, chromosome segregation, mitotic progression, and cell-cycle regulation, whereas downregulated pathways were enriched for extracellular matrix organization, epithelial differentiation, leukocyte adhesion, and developmental processes. **(E)** Expression of selected genes involved in angiogenic signaling (ANGPT2, CXCR4, DLL4, KDR, KIT), cell-cycle regulation and proliferation (AURKB, BIRC5, MCM2, PCNA, MCM5, UBE2C, CDC20), oxidative stress regulation (NOX4, SOD1), nitric oxide signaling (NOS3), and mitochondrial homeostasis (BNIP3L). Individual data points represent biological replicates. **(F)** Heatmap showing expression patterns of selected genes associated with angiogenesis, proliferation, oxidative stress regulation, nitric oxide signaling, and mitochondrial function. Gene expression values are displayed as Z-scores. Data are shown as individual donor-derived MCEC lines. Statistical significance was determined by differential expression analysis with false discovery rate correction. *P < 0.05, **P < 0.01, ***P < 0.001.

Gene set enrichment analysis revealed marked activation of pathways related to DNA replication, chromosome segregation, mitotic progression, and cell-cycle checkpoint signaling in HFrEF MCECs (**Fig. 2D**). Consistent with these findings, several key regulators of cell-cycle progression and mitosis, including AURKB, BIRC5, MCM2, MCM5, PCNA, UBE2C, and CDC20, were significantly upregulated (Fig. 2E,F), indicating enhanced proliferative activation of HFrEF endothelial cells.

Analysis of genes involved in angiogenic signaling revealed substantial remodeling rather than uniform suppression of angiogenic pathways. Expression of KDR (VEGFR2), a major mediator of VEGF-dependent endothelial signaling, was significantly reduced, whereas KIT expression was increased and ANGPT2 tended to be elevated (**Fig. 2E,F**). Additional angiogenesis-associated genes, including CXCR4 and DLL4, also displayed altered expression patterns, supporting reprogramming of angiogenic signaling networks in HFrEF endothelial cells.

Genes involved in redox regulation and mitochondrial homeostasis were likewise altered. NOX4 expression showed a tendency toward reduction, whereas BNIP3L expression was decreased. NOS3 expression remained unchanged between groups (**Fig. 2E,F** Together, these findings indicate proliferative activation accompanied by angiogenic and mitochondrial remodeling.

### 5. HFrEF endothelial cells display enhanced angiogenic and proliferative activity

To validate the functional consequences of endothelial transcriptional remodeling in HFrEF, we analyzed proliferation- and angiogenesis-related programs in the snRNA-seq dataset and assessed angiogenic function in primary MCECs isolated from healthy and failing hearts. Differential expression analysis revealed changes in several angiogenesis-associated genes, including *KDR, KIT, ANGPT2, PGF, APLN, CXCR4, ESM1,* and *DLL4* (**Supplementary Fig. 3A**). However, these gene-level differences did not translate into a significant alteration in the overall angiogenesis gene signature between healthy and HF endothelial cells (**Fig. 3C**; Supplementary Fig. **3B**). In contrast, endothelial cells from HFrEF hearts showed increased S-phase and G2/M-phase gene signature scores in selected endothelial subpopulations, particularly among activated endothelial cells, indicating enhanced cell-cycle activity (**Fig. 3A,B**). This increase in cell-cycle activity was also reflected in the elevated S-phase gene scores observed in the supplementary analysis (**Supplementary Fig. 3B**). Furthermore, despite the lack of significant changes in the overall angiogenesis signature, several angiogenesis-associated genes displayed differential expression across endothelial subpopulations (**Fig. 3D**). Functional assessment of angiogenesis revealed enhanced network formation by HFrEF-derived endothelial cells. Under basal conditions, HF MCECs formed more extensive capillary-like structures characterized by increased total tube length and a greater number of junctions compared with endothelial cells from healthy hearts, whereas the number of meshes was not significantly different (**Fig. 3E–H**). Consistent with the transcriptomic findings, metabolic activity (measured by MTT assay) was increased in HFrEF endothelial cells under basal conditions (**Fig. 3I**). These findings indicate that endothelial cells isolated from failing hearts retain a highly proliferative and angiogenically active phenotype.

**Figure 3.**
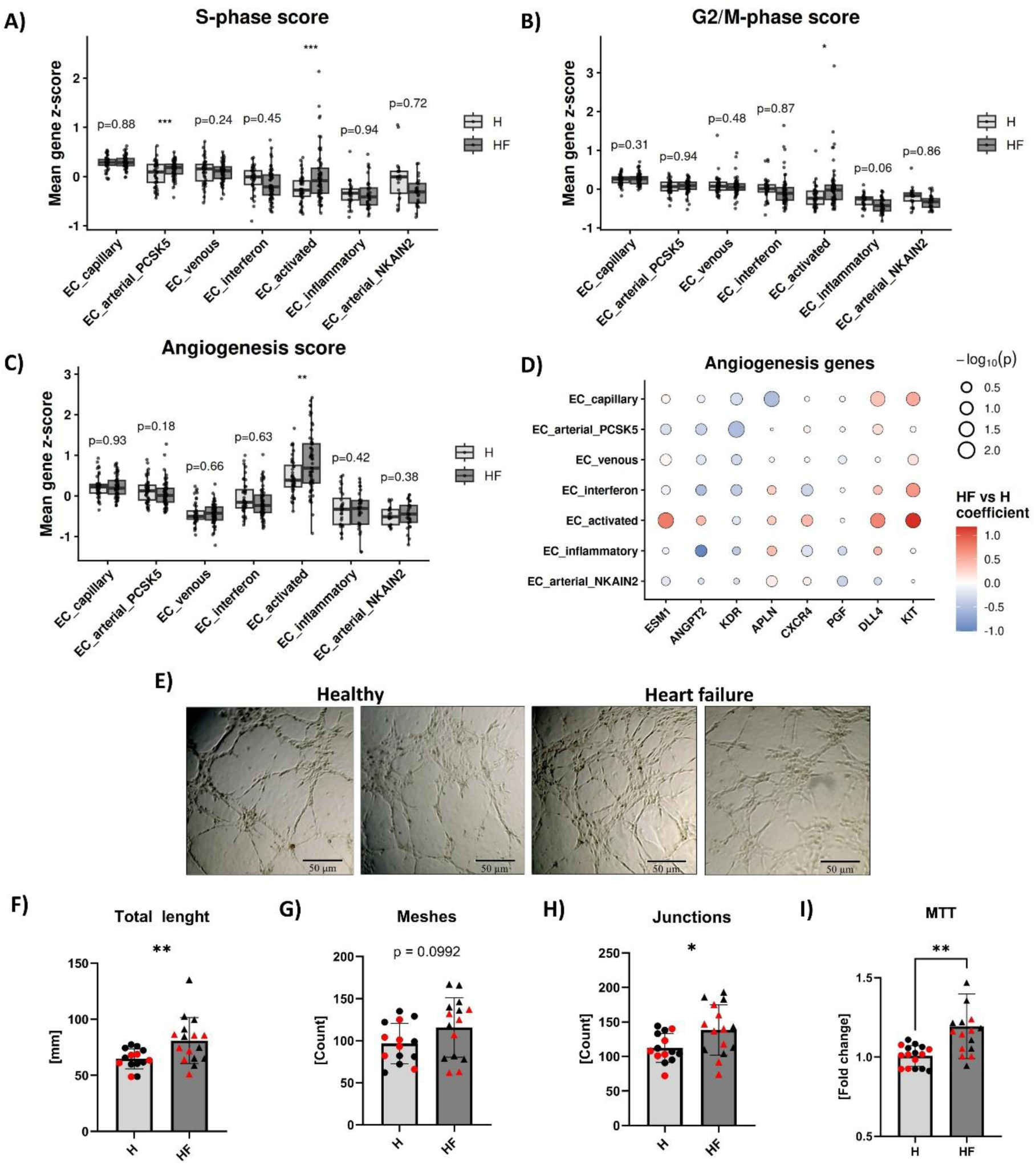
Endothelial proliferation and angiogenic responses in heart failure. (A–C) Gene signature scores for S-phase (**A**), G2/M-phase (**B**), and angiogenesis (**C**) across endothelial subpopulations in healthy (H) and heart failure (HF) samples derived from snRNA-seq. **(D)** Dot plot showing differential expression of angiogenesis-related genes across endothelial subpopulations (HF vs H). Color indicates regression coefficient (HF vs H), dot size represents −log₁₀(p), and black outlines indicate FDR < 0.05. For all snRNA-seq analyses (**A–D**), comparisons were performed using linear models adjusted for age, sex, and dataset, with p values adjusted within each gene set. **(E)** Representative images of endothelial tube formation under control conditions in cells derived from healthy and HF samples. **(F–H)** Quantification of angiogenesis including total tube length (**F**), number of meshes (**G**), and number of junctions (**H**).**(I)** MTT assay. Red data points indicate cell lines whose results are also presented in Figure 8. For all in vitro experiments (**F–I**), statistical significance was assessed using Student’s t-test. \**P* < 0.05; \*\**P* < 0.01.

### 6. HFrEF endothelial cells display altered redox homeostasis and impaired nitric oxide signaling

To investigate mechanisms underlying endothelial dysfunction in HFrEF, we assessed intracellular redox balance in isolated MCECs. H₂DCFDA fluorescence, reflecting the bulk intracellular oxidant-sensitive signal, did not differ significantly between healthy and HFrEF-derived endothelial cells (**Fig. 4A**). TNF-α stimulation increased the signal in both groups. Protein abundance of NOX2 and phosphorylation of p47phox, components of the NADPH oxidase system, were significantly reduced in HFrEF-derived endothelial cells, whereas NOX4 expression showed a similar but non-significant trend (**Fig. 4B,C**). SOD1 protein and transcript levels were also reduced in HFrEF-derived MCECs (**Fig. 4C,D**), indicating remodeling of endothelial oxidant-generating and antioxidant regulatory pathways.

**Figure 4.**
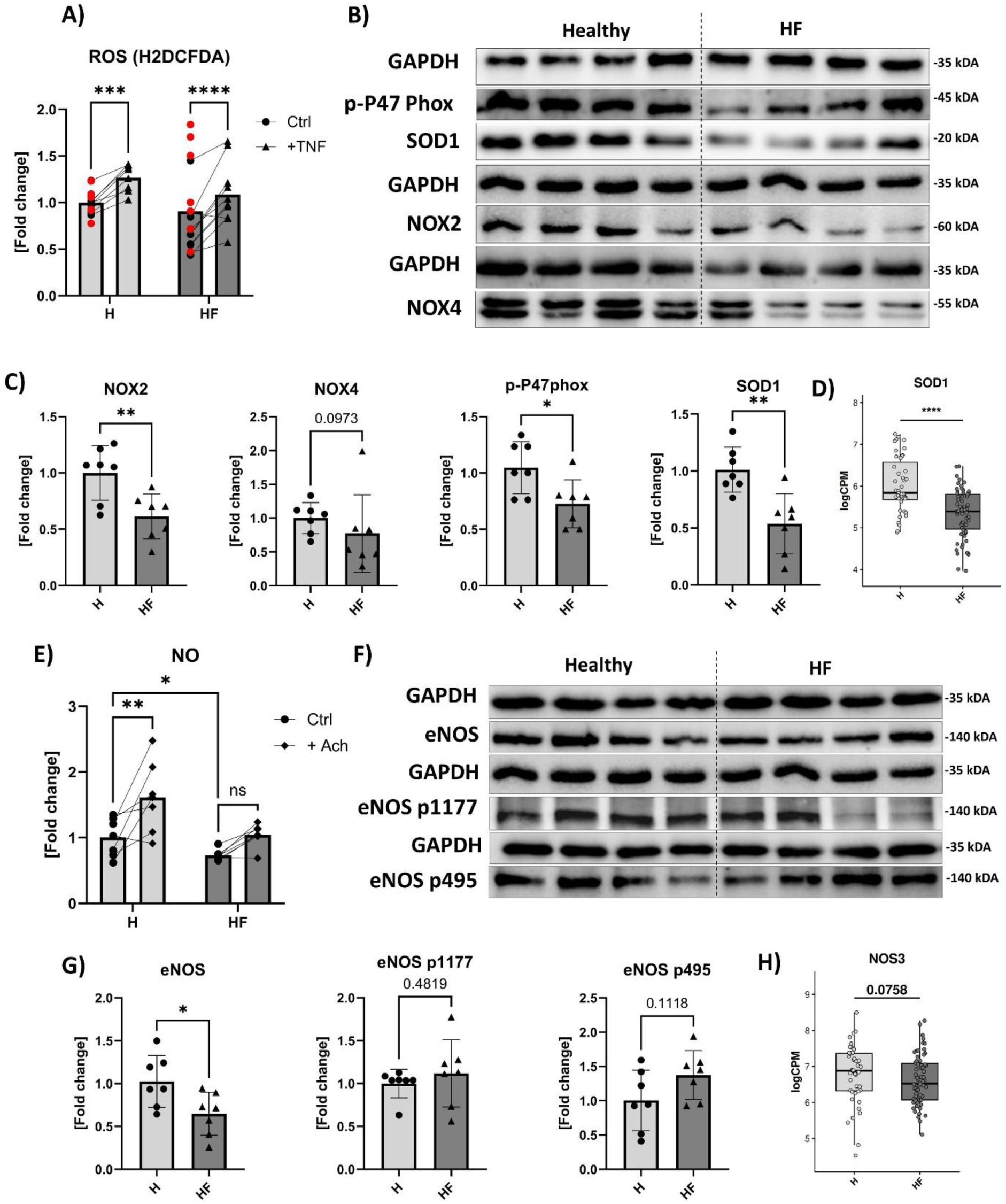
Altered oxidative stress and nitric oxide signaling in heart failure endothelial cells. **(A)** Reactive oxygen species (ROS) levels in endothelial cells from healthy (H) and heart failure (HF) samples under basal conditions and following TNF-α stimulation (measured by H2DCFDA staining). **(B)** Representative immunoblots of oxidative stress–related proteins (p-P47phox, SOD1, NOX2, NOX4) in endothelial cells from H and HF samples, with GAPDH as loading control. **(C)** Quantification of NOX2, NOX4, p-P47phox, and SOD1 protein levels (fold change relative to H). **(D)** SOD1 gene expression from snRNA-seq data comparing H vs HF endothelial cells. **(E)** Nitric oxide (NO) production in endothelial cells from H and HF under basal conditions, and acetylcholine (ACh) treatment. **(F)** Representative immunoblots of eNOS, phosphorylated eNOS (Ser1177), and eNOS (Thr495) in H and HF endothelial cells, with GAPDH as loading control. **(G)** Quantification of eNOS, eNOS p1177, and eNOS p495 protein levels. **(H)** NOS3 gene expression from snRNA-seq data comparing H vs HF endothelial cells. Lines connect measurements obtained from the same cell line under the two treatment conditions. Red data points indicate cell lines whose results are also presented in Figure 8. For comparisons between two groups, statistical significance was assessed using Student’s t-test. In **A)** statistical analysis was performed using a mixed-effects model fitted by restricted maximum likelihood (REML), in **E)** using two-way ANOVA. *P < 0.05, **P < 0.01, ***P < 0.001, ****P < 0.0001.

Despite the absence of a significant difference in bulk intracellular oxidant-sensitive fluorescence, NO bioavailability was impaired in HFrEF endothelial cells. Both basal NO production and NO production following acetylcholine (ACh) stimulation were significantly reduced in HFrEF-derived MCECs compared with healthy controls (**Fig. 4E**). Reduced NO production was associated with decreased eNOS protein abundance and increased inhibitory phosphorylation at Thr495, whereas activating phosphorylation at Ser1177 was unchanged (**Fig. 4F,G**). NOS3 transcript levels were not significantly altered in the snRNA-seq dataset (**Fig. 4H**), suggesting that impaired eNOS signaling may predominantly involve post-transcriptional regulation.

To further assess the inflammatory activation state of isolated endothelial cells, expression of the adhesion molecules ICAM-1 and VCAM-1 was examined under basal conditions and following TNF-α stimulation. Basal expression of both adhesion molecules was low and did not differ between healthy and HF endothelial cells. TNF-α induced a marked increase in ICAM-1 expression in both groups, whereas VCAM-1 exhibited a similar trend (**Supplementary Fig. 4**). These findings indicate that, despite evidence of endothelial activation in vivo, isolated HFrEF endothelial cells do not retain a robust constitutive pro-inflammatory phenotype ex vivo and remain responsive to inflammatory stimulation.

### 7. HFrEF endothelial cells exhibit mitochondrial remodeling, increased mitochondrial oxidative stress, and reduced mitochondrial content

Given the suppression of mitochondrial pathways observed in both in vivo and in expanded MVECs, we next investigated mitochondrial structure and function in primary cardiac microvascular endothelial cells. Immunoblot analysis demonstrated a significant reduction in TFAM protein abundance in HFrEF endothelial cells, whereas expression of the mitochondrial biogenesis regulator PGC1α was not altered (**Fig. 5A,B**). Endothelial cells from HFrEF hearts showed a trend toward lower TFAM transcript expression (P = 0.0502) in the snRNA-seq dataset, although this difference did not reach statistical significance, while PPARGC1A expression remained unchanged (**Fig. 5C**).

**Figure 5.**
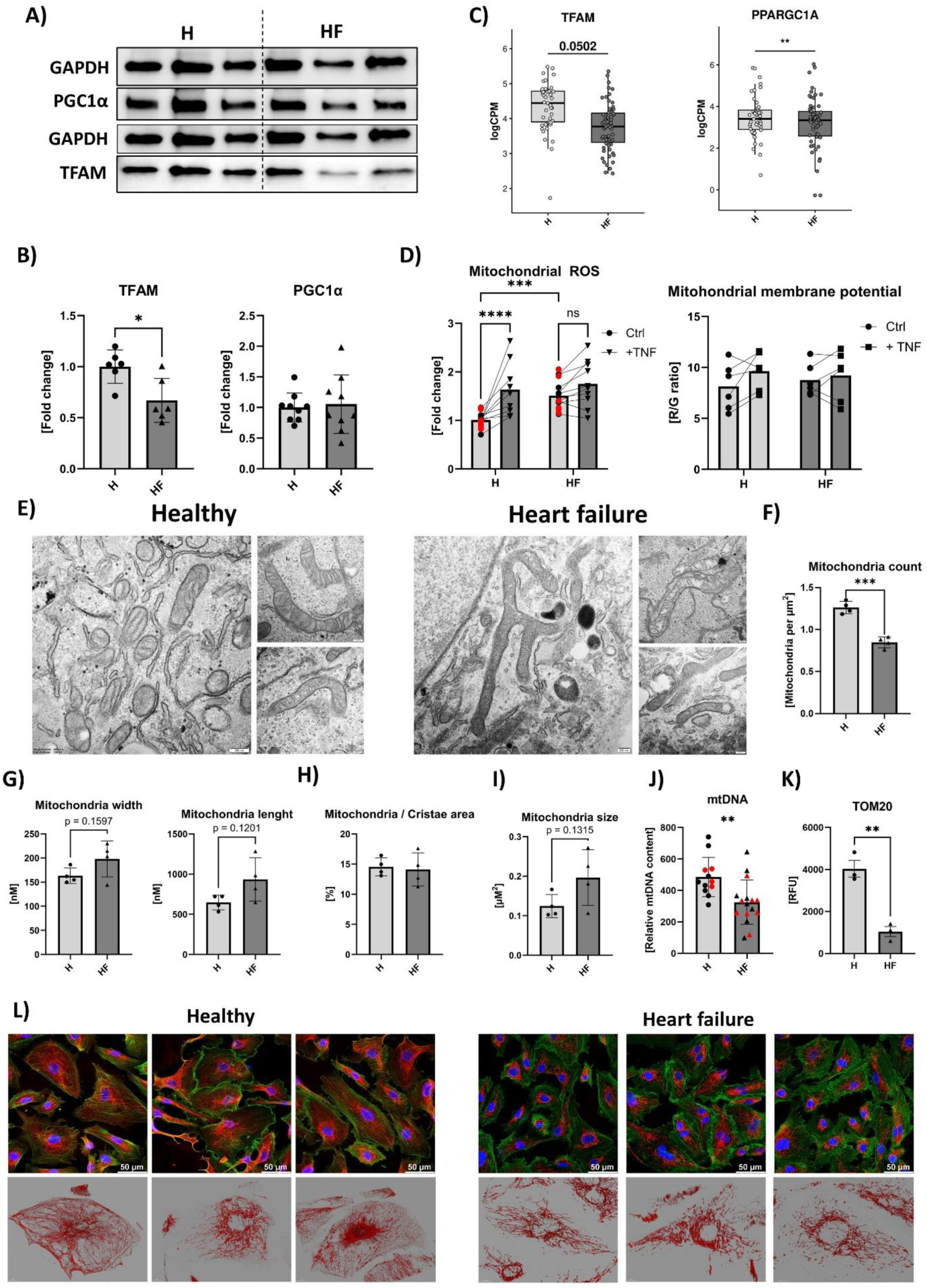
Mitochondrial alterations in endothelial cells from heart failure. **(A)** Representative immunoblots of PGC1α and TFAM in endothelial cells from healthy (H) and heart failure (HF) samples, with GAPDH as loading control. **(B)** Quantification of TFAM and PGC1α protein levels (fold change relative to H). **(C)** TFAM and PPARGC1A gene expression from snRNA-seq data comparing H vs HF endothelial cells. **(D)** Mitochondrial reactive oxygen species (ROS) and mitochondrial membrane potential in endothelial cells from H and HF under basal conditions and following TNF-α stimulation. Lines connect measurements obtained from the same cell line under the two treatment conditions. Red data points indicate cell lines whose results are also presented in Figure 8. **(E)** Representative transmission electron microscopy images of mitochondria in endothelial cells from H and HF samples. **(F)** Quantification of mitochondrial number per unit area. **(G)** Quantification of mitochondrial width and length. **(H)** Mitochondria-to-cristae area ratio. **(I)** Quantification of mitochondrial size. **(J)** Relative mtDNA content. **(K)** Relative TOM20 fluorescence intensity. **(L)** Representative confocal images showing TOM20, F-actin and nuclei in healthy and HFrEF endothelial cell lines. TOM20 is shown in red, F-actin in green and nuclei in blue. Upper panels show maximum intensity projections, whereas lower panels show representative 3D reconstructions of TOM20-labelled mitochondrial structures. For snRNA-seq analysis (**C**), comparisons were performed using linear models adjusted for age, sex, and dataset. Statistical comparisons in panels (**A–B**) and (**E–K**) were performed using unpaired Student’s t-tests; panel D was analyzed using a mixed-effects model fitted by restricted maximum likelihood (REML). *P < 0.05, **P < 0.01, ***P < 0.001, ****P < 0.0001.

To determine whether these molecular alterations were associated with mitochondrial oxidative stress, mitochondrial superoxide production was assessed using MitoSOX staining. HFrEF endothelial cells displayed significantly increased mitochondrial ROS generation under basal conditions compared with healthy controls (**Fig. 5D**). TNF-α stimulation increased mitochondrial ROS production only in healthy cells, suggesting maximal production in HF cells in basal state. In contrast, mitochondrial membrane potential did not differ significantly between healthy and HFrEF endothelial cells.

Transmission electron microscopy (TEM) revealed differences in mitochondrial abundance between healthy and HFrEF-derived endothelial cells (**Fig. 5E**). Quantitative morphometric analysis demonstrated a significantly reduced number of mitochondria per unit area in HFrEF endothelial cells (**Fig. 5F**). However, no statistically significant differences were observed in mitochondrial width or length (**Fig. 5G**), mitochondria-to-cristae area ratio (**Fig. 5H**), or overall mitochondrial size (**Fig. 5I**). These findings suggest that mitochondrial depletion, rather than detectable changes in mitochondrial dimensions, is a prominent feature of HFrEF-derived endothelial cells.

Consistent with reduced mitochondrial abundance, HFrEF endothelial cells exhibited a significant decrease in relative mtDNA content compared with healthy controls (**Fig. 5J**). Confocal imaging of TOM20-labelled mitochondria further demonstrated altered mitochondrial organization in HFrEF endothelial cells (**Fig. 5K,L**). HFrEF endothelial cells displayed weaker and more heterogeneous TOM20 staining with less uniform mitochondrial distribution throughout the cytoplasm. Differences in cytoskeletal organization were also observed. Healthy endothelial cells exhibited prominent F-actin stress fibers spanning the cell body, whereas HFrEF endothelial cells demonstrated a less organized actin architecture with fewer clearly defined transcellular stress fibers and increased structural heterogeneity.

Together, these findings demonstrate that endothelial cells isolated from failing hearts undergo extensive mitochondrial remodeling characterized by increased mitochondrial oxidative stress, altered morphology, and reduced mitochondrial content, supporting the presence of intrinsic mitochondrial dysfunction in HFrEF endothelium.

### 8. HFrEF endothelial cells exhibit impaired mitochondrial respiration despite preserved cellular energetic status

To determine whether the structural and molecular mitochondrial abnormalities observed in HFrEF endothelial cells translated into functional metabolic impairment, mitochondrial respiration and glycolytic activity were assessed using extracellular flux analysis. HFrEF endothelial cells displayed markedly reduced oxygen consumption throughout the mitochondrial stress test compared with healthy controls (**Fig. 6A**). Quantitative analysis revealed significant reductions in basal respiration, ATP production, maximal respiratory capacity, and spare respiratory capacity, indicating profound impairment of oxidative phosphorylation (**Fig. 6B**).

**Figure 6.**
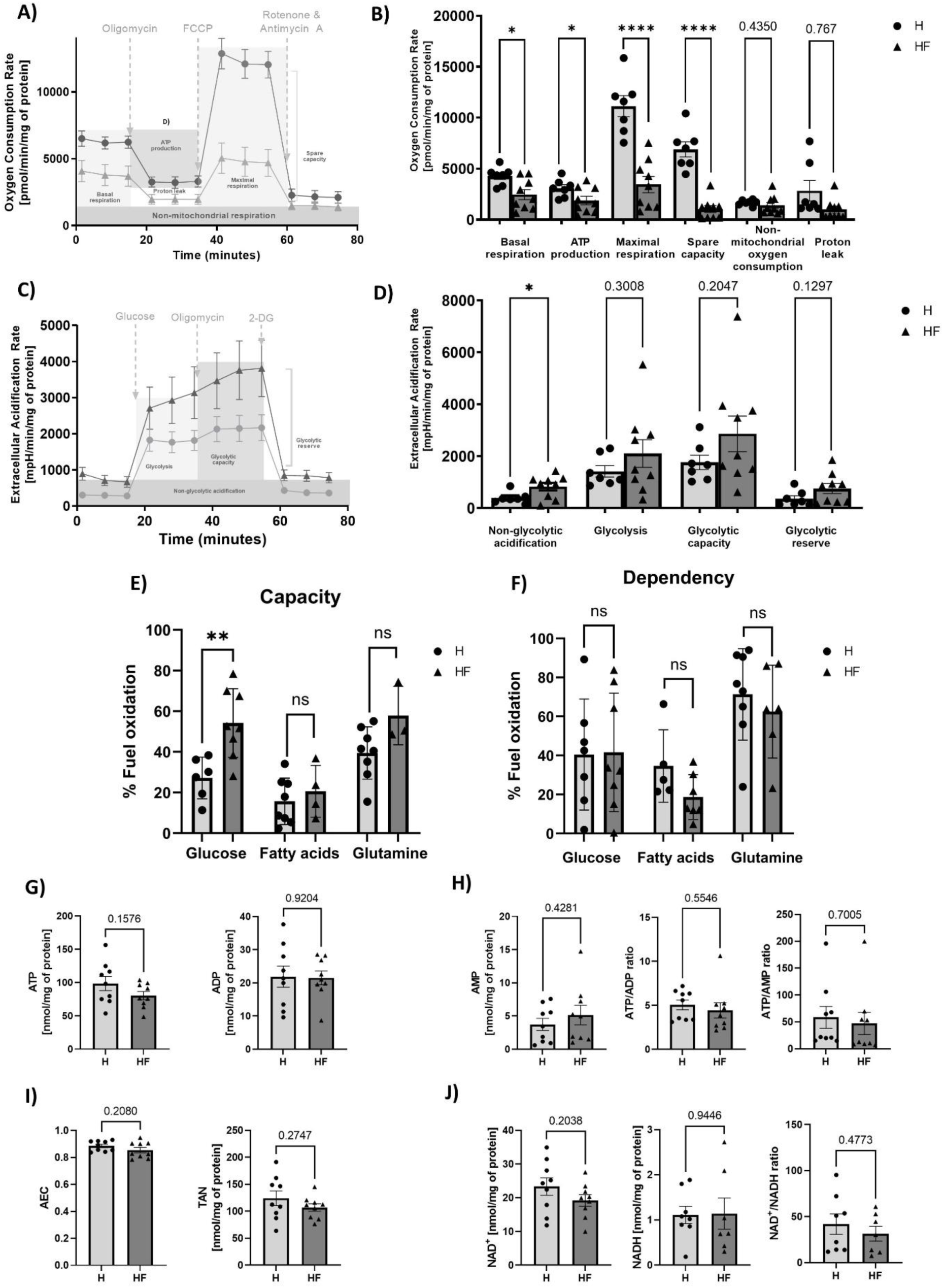
Metabolic profiling of MCECs using extracellular flux analysis, intracellular energy metabolites, redox balance, and substrate oxidation. (**A**) Representative traces of oxygen consumption rate (OCR) over time during the mitochondrial stress test in healthy (H) and heart failure (HF) MCECs. (**B**) Quantification of mitochondrial respiration parameters derived from the OCR traces. (**C**) Representative traces of extracellular acidification rate (ECAR) over time during the glycolysis stress test. (**D**) Quantification of glycolytic function parameters derived from the ECAR traces. (**E**) Substrate oxidation capacity, expressed as the percentage of fuel oxidation capacity for glucose, fatty acids, and glutamine in H and HF MCECs. (**F**) Substrate dependency, expressed as the percentage of fuel oxidation supported by glucose, fatty acids, and glutamine in H) and HF MCECs. Intracellular concentrations of (**G**) ATP and ADP in healthy (H) and HF MCECs. (**H**) Intracellular AMP concentration and calculated ATP/ADP and ATP/AMP ratios. (**I**) Adenylate energy charge (AEC) and total adenine nucleotides (TAN). (**J**) Intracellular concentrations of NAD+ and NADH and the calculated NAD+/NADH ratio. Data are presented as mean ± SEM. *P*-values were calculated using an unpaired Student’s *t*-test; n = 4–10. ns, not significant; *\** < 0.05; *\*\** < 0.01; **\*\*\*\*** < 0.0001.

In contrast, glycolytic function exhibited a trend toward increased activity. Although non-glycolytic acidification was reduced in HFrEF endothelial cells, no significant differences were observed in glycolysis, glycolytic capacity, or glycolytic reserve between groups (**Fig. 6C,D**). These findings suggest that mitochondrial dysfunction was not accompanied by compensatory enhancement of glycolytic flux.

To further characterize mitochondrial substrate utilization, we performed Seahorse XF Mito Fuel Flex assays. HFrEF-derived MCECs exhibited a significantly greater relative capacity for glucose oxidation compared with healthy donor-derived MCECs, whereas relative capacities for fatty acid and glutamine oxidation did not differ significantly between groups (**Fig. 6E**). In contrast, dependency on glucose, fatty acid, and glutamine oxidation was not significantly different between HFrEF-derived and healthy donor-derived MCECs (**Fig. 6F**). These findings indicate that increased relative capacity for glucose oxidation was not accompanied by a detectable increase in dependency on glucose oxidation.

Despite impaired mitochondrial respiration, intracellular adenine nucleotide concentrations remained largely preserved. Levels of ATP and ADP did not differ significantly between healthy and HFrEF endothelial cells (**Fig. 6G**), and AMP levels, ATP/ADP ratio, and ATP/AMP ratio were also unchanged (**Fig. 6H**). Similarly, adenylate energy charge and total adenine nucleotide pool were maintained (**Fig. 6I**). Intracellular NAD+ and NADH levels, as well as the NAD+/NADH ratio, did not differ significantly between groups (**Fig. 6J**). Together, these findings indicate preservation of overall cellular energy and redox homeostasis despite impaired mitochondrial respiration.

To identify transcriptional regulators potentially associated with the observed suppression of mitochondrial programs, transcription factor activity analysis was performed in endothelial cells from the snRNA-seq datasets (**Supplementary Fig. 5**). HFrEF endothelial cells exhibited reduced activity of PPARGC1A, RXRA, PPARA, SOX17, MAF and BACH1, together with increased activity of SOX4, E2F3, HEY1, TAL1, FOXC1 and HDAC3. Notably, aerobic respiration scores strongly correlated with PPARGC1A, SOX17, RXRA, PPARA and MAF activity, whereas E2F3 and HDAC3 activity showed inverse associations. These findings identify candidate transcriptional regulators associated with suppression of endothelial mitochondrial programs in HFrEF.

### 9. HFrEF is associated with altered endothelial survival, impaired microvascular maintenance, and increased vessel destabilization

To determine whether the enhanced angiogenic and proliferative phenotype was accompanied by altered endothelial survival, cell viability and apoptosis were assessed under basal conditions and following TNF-α stimulation (**Fig. 7A–C**). Under basal conditions, HFrEF-derived endothelial cells exhibited altered survival characteristics. Notably, TNF-α elicited divergent apoptotic responses in the two groups, showing a trend toward increased apoptosis in healthy endothelial cells, whereas apoptosis tended to decrease in HFrEF-derived cells. This differential response was supported by a significant disease-by-treatment interaction, suggesting that endothelial cells from failing hearts respond differently to inflammatory stimulation.

**Figure 7.**
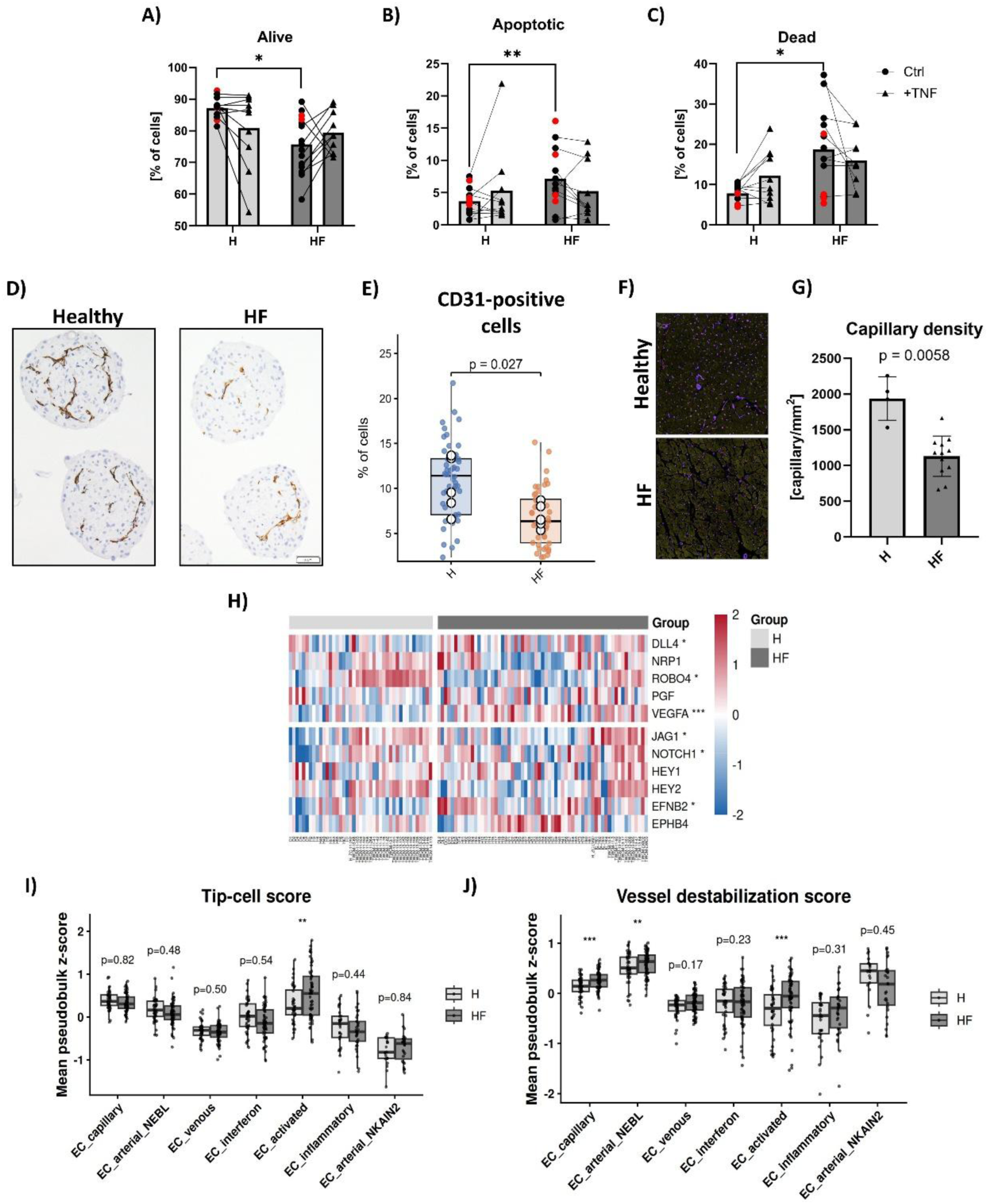
Endothelial cell survival, apoptosis, microvascular rarefaction, and vessel destabilization in HFrEF. (**A–C**) Quantification of viable (**A**), apoptotic (**B**), and dead (**C**) endothelial cells derived from healthy control (H) and heart failure (HF) hearts under basal conditions (Ctrl) or following TNF-α stimulation (+TNF), assessed by Annexin V-based analysis. (**D–E**) Analysis of endothelial cells in engineered cardiac microtissues, as described in the corresponding panels. (**F**) Representative images of myocardial capillary networks in healthy donor and HF hearts. (**G**) Quantification of capillary density. (**H**) Heatmap showing expression of selected genes associated with endothelial tip-cell identity and vessel destabilization across healthy and HF samples. (**I**) Tip-cell signature scores across endothelial subpopulations. (**J**) Vessel destabilization signature scores across endothelial subpopulations. For transcriptomic analyses (**H–J**), comparisons between HF and healthy samples were performed within each endothelial subpopulation using linear models adjusted for age, sex, and dataset, as applicable. Red data points in panels **A–C** indicate cell lines whose results are also presented in Figure 8. In (**A-C**) data were analyzed using a linear mixed-effects model fitted by restricted maximum likelihood (REML), with disease status (healthy control vs. HFrEF), TNF-α treatment (untreated vs. TNF-α-treated), and their interaction as fixed effects, and cell line as a random effect. Where appropriate, post hoc multiple comparisons were performed with adjustment for multiple testing. A two-sided P value < 0.05 was considered statistically significant. \**P* < 0.05; \*\**P* < 0.01.

To determine whether the endothelial abnormalities observed in isolated MCECs were associated with impaired vascular maintenance in more complex tissue environments, endothelial persistence was assessed in engineered cardiac microtissues containing healthy donor- or HFrEF-derived endothelial cells. Histological analysis demonstrated a significant reduction in the proportion of CD31-positive endothelial cells within microtissues containing HFrEF-derived MCECs compared with healthy controls (**Fig. 7D,E**). Consistent with impaired microvascular maintenance, capillary density was reduced in HFrEF myocardium compared with healthy donor hearts (**Fig. 7F,G**).

To further investigate endothelial programs associated with angiogenic remodeling, single-nucleus RNA sequencing data were interrogated using endothelial tip-cell and vessel destabilization gene signatures. Expression of genes associated with endothelial tip-cell identity and vessel destabilization differed across endothelial populations (**Fig. 7H**). Tip-cell scores were largely preserved across endothelial subpopulations, with a significant increase observed only within activated endothelial cells (**Fig. 7I**). In contrast, vessel destabilization scores were significantly increased in capillary, arterial, and activated endothelial populations from HFrEF hearts (**Fig. J**).

To evaluate whether endothelial functional heterogeneity was associated with clinical characteristics or pharmacotherapy exposure, variance partitioning analysis was performed using a composite endothelial functional phenotype derived from principal component analysis of cellular assays, including mitochondrial ROS production, angiogenesis, apoptosis, and viability (**Supplementary Fig. 6**). The multivariable model explained a moderate proportion of total variance (R² = 0.576); however, no individual clinical or therapeutic variable exerted a dominant effect. Disease etiology and vasopressor requirement demonstrated the largest independent contributions, whereas guideline-directed HF therapies contributed minimally to model explanatory power.

Together, these findings indicate that HFrEF is associated with altered endothelial survival, reduced endothelial persistence in engineered cardiac microtissues, reduced myocardial capillary density, and increased vessel destabilization, despite evidence of endothelial activation and enhanced angiogenic activity in isolated endothelial cells. The divergent apoptotic responses to TNF-α further suggest that endothelial stress responses are altered in HFrEF.

### 10. Mitochondrial ROS scavenging differentially modulates the endothelial phenotype in HFrEF

To investigate whether mitochondrial oxidative stress contributes to the altered endothelial phenotype in HFrEF, MCECs derived from healthy controls and patients with HFrEF were treated with the mitochondria-targeted antioxidant MitoTEMPO (2.5 μM) for 48 hours. MitoTEMPO reduced intracellular ROS levels, as assessed using H₂DCFDA and CellROX, with statistically significant reductions observed in HFrEF-derived cells (**Fig. 8A,B**). Mitochondrial ROS levels were higher in untreated HFrEF-derived cells than in healthy controls, and MitoTEMPO significantly reduced mitochondrial ROS in the HFrEF group (**Fig. 8C**). In contrast, relative mtDNA content was not significantly affected by MitoTEMPO treatment (**Fig. 8D**).

**Figure 8.**
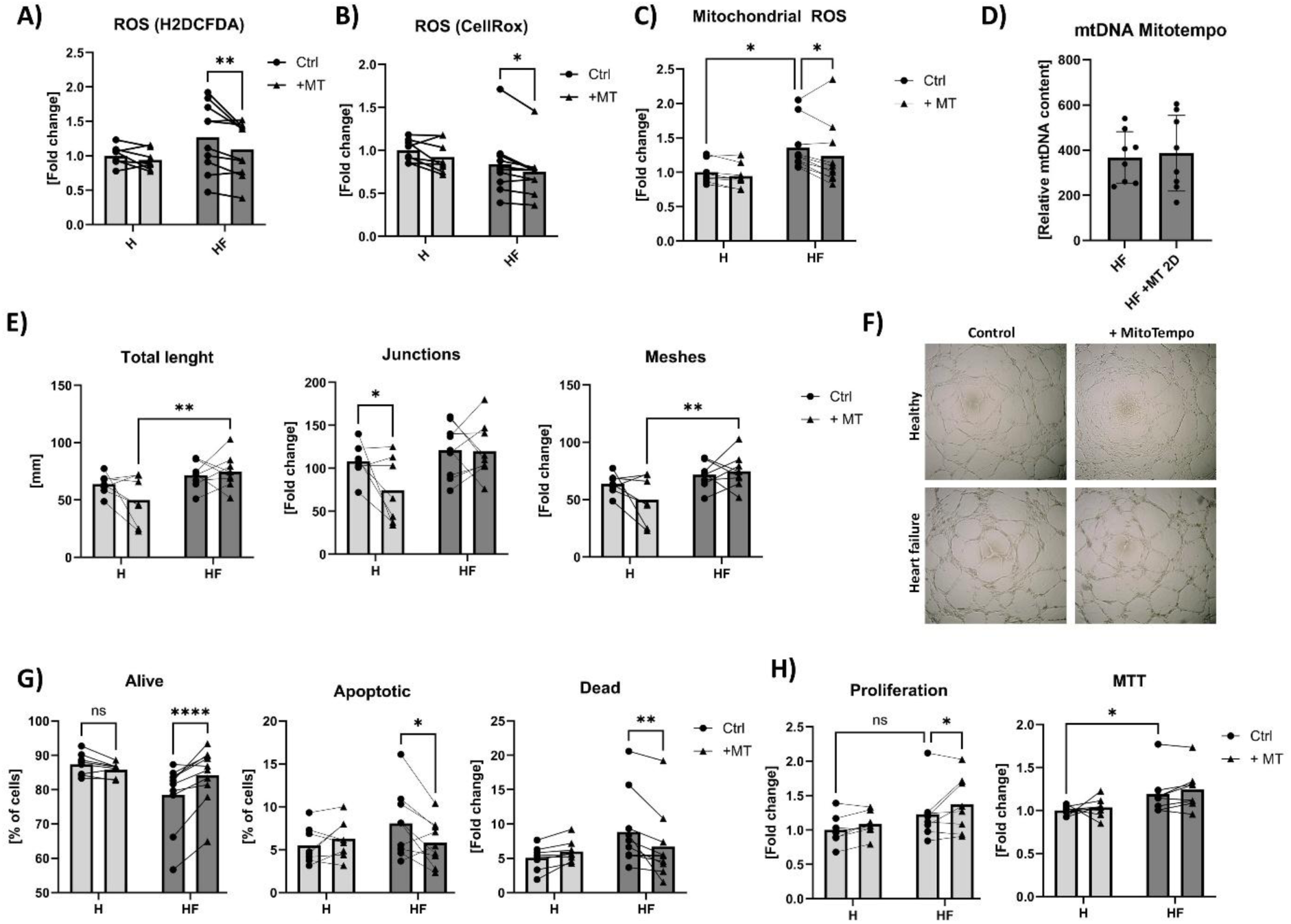
Effects of mitochondrial ROS scavenging with MitoTempo on oxidative stress, angiogenic function, and survival of microvascular endothelial cells. (**A–B**) Total intracellular reactive oxygen species (ROS) levels measured using H2DCFDA (**A**) and CellROX (B) in healthy control (H) and heart failure (HF) microvascular endothelial cells cultured under control conditions (Ctrl) or treated with 2.5 μM MitoTempo (MT) for 2 days. (**C**) Mitochondrial ROS levels in H and HF endothelial cells under control conditions or following MT treatment. (**D**) Relative mtDNA content in HF endothelial cells under control conditions and after 2 days of MT treatment. (**E**) Quantification of endothelial tube formation, including total network length, number of junctions, and number of meshes, in H and HF cells under control conditions or following MT treatment. (**F**) Representative images of tube formation in healthy and HF endothelial cells cultured under control conditions or treated with MT. (**G**) Endothelial cell viability (alive), apoptosis, and cell death, expressed as percentages of total cells; (**H**) cell proliferation assessed by DNA quantification using the CyQUANT proliferation assay; and metabolic activity assessed using the MTT assay. Data are presented as individual values with bars representing mean values. Statistical significance was assessed using two-way ANOVA for panels **A**–**C** and **E**–**H**, and an unpaired Student’s t-test for panel **D**. *\** < 0.05, *\*\** < 0.01, *\*\*\*\** < 0.0001; ns, not significant.

The functional effects of MitoTEMPO on angiogenic capacity differed between the groups. In healthy MCECs, MitoTEMPO reduced the number of junctions and meshes formed, indicating impaired capillary-like network formation, whereas no significant treatment-related changes were observed in HFrEF-derived cells (**Fig. 8E,F**). Analysis of cell survival revealed that MitoTEMPO significantly increased the proportion of viable cells and reduced the proportions of apoptotic and dead cells in the HFrEF group, while these effects were not evident in healthy controls (**Fig. 8G**). In addition, MitoTEMPO increased proliferation in HFrEF-derived MCECs, with no significant effect in healthy cells. Metabolic activity, assessed by the MTT assay, was not affected significantly following treatment in the HFrEF group (**Fig. 8H**).

Together, these findings indicate that mitochondrial ROS scavenging has context-dependent effects on cardiac microvascular endothelial cells. In HFrEF-derived cells, MitoTEMPO reduced oxidative stress and was associated with improved cell survival and increased proliferation, whereas in healthy cells it impaired selected measures of angiogenic network formation. These results suggest that mitochondrial redox modulation may differentially affect endothelial function depending on the underlying disease state.

## Discussion

In the present study, we provide an integrated characterization of primary human MCECs isolated from failing HFrEF hearts and non-failing donor myocardium. Our principal finding is that HFrEF is associated with a persistent endothelial phenotype in which increased proliferative and angiogenic activity coexists with mitochondrial dysfunction, impaired nitric oxide signaling, altered stress responses, and compromised microvascular integrity. Although HFrEF-derived MCECs demonstrated enhanced proliferation and capillary-like network formation in vitro, endothelial persistence was reduced in engineered cardiac microtissues and capillary density was reduced in failing myocardium. These findings suggest that endothelial activation does not necessarily translate into effective vascular maintenance. The distinction between angiogenic activity and the formation of stable, functional vessels is well established in vascular biology and depends on coordinated signaling, endothelial behavior, and vessel stabilization ^14–17^ .

This distinction may be relevant to the challenges encountered in therapeutic angiogenesis. Although growth-factor-based approaches have been investigated extensively in ischemic heart disease, they have not consistently improved major clinical outcomes. A meta-analysis of randomized controlled trials found no significant reduction in mortality or major adverse cardiovascular events, despite evidence of short-term improvement in left ventricular ejection fraction ^18^ . These findings concern ischemic heart disease and should not be extrapolated to all forms of HFrEF. Nevertheless, our results raise the possibility that stimulating angiogenic signaling may be insufficient when endothelial cells cannot maintain viability and stable vascular organization. Vascular regenerative strategies may therefore need to consider not only vessel growth, but also the persistence and functional integrity of the resulting microvascular network.

Several findings support this interpretation. HFrEF-derived MCECs exhibited increased proliferation and enhanced capillary-like network formation, together with increased expression of cell-cycle-associated genes, including BIRC5, AURKB, UBE2C, CDC20, and members of the MCM family. Angiogenic signaling was also remodeled, with altered expression of genes including ANGPT2, DLL4, CXCR4, and KDR. These changes suggest a reorganization of proliferative and vascular regulatory programs rather than a uniform increase in angiogenic signaling. Consistent with this interpretation, single-nucleus transcriptomic analyses showed largely preserved tip-cell signatures alongside increased vessel destabilization signatures in capillary, arterial, and activated endothelial populations. Importantly, the reduced endothelial representation in engineered cardiac microtissues, together with reduced myocardial capillary density, suggests that endothelial activation and enhanced angiogenic activity may be insufficient to preserve microvascular integrity in HFrEF. Collectively, these findings support a model of non-productive angiogenic remodeling in HFrEF.

A second major finding is the extent of mitochondrial remodeling in HFrEF-derived endothelial cells. Transcriptomic analyses identified suppression of mitochondrial and oxidative phosphorylation pathways across multiple endothelial subpopulations, while functional experiments demonstrated reductions in basal, ATP-linked, maximal, and spare respiratory capacity. These changes were accompanied by reduced TFAM abundance, decreased relative mtDNA content, and increased mitochondrial ROS. Despite impaired mitochondrial respiration, cellular adenine nucleotide levels and indices of energetic status remained largely preserved. The Seahorse Mito Fuel Flex analyses further revealed a selective alteration in mitochondrial substrate-use capacity. HFrEF-derived MCECs showed increased relative capacity for glucose oxidation, whereas relative capacities for fatty acid and glutamine oxidation did not differ significantly between groups. Importantly, dependency on glucose, fatty acid, and glutamine oxidation was not significantly altered. Thus, the increased capacity for glucose oxidation does not necessarily indicate greater basal reliance on glucose or enhanced glycolytic flux. Rather, these findings suggest that the capacity to utilize individual mitochondrial fuels can be altered despite an overall reduction in respiratory performance. Mitochondria in endothelial cells also contribute to redox signaling and metabolic adaptation, rather than serving exclusively as energy-generating organelles ^19,20^. Thus, the observed mitochondrial phenotype may affect endothelial homeostasis and stress adaptation even in the absence of detectable depletion of cellular adenine nucleotide pools.

Transcription factor activity analyses further identified reduced activity of PPARGC1A-, RXRA-, PPARA-, SOX17-, MAF-, and BACH1-associated programs, several of which correlated with aerobic respiration scores. These associations identify candidate regulatory pathways linking endothelial metabolic state to mitochondrial function and vascular homeostasis. Previous studies have implicated endothelial PGC-1α and SOX17 in vascular function and endothelial regeneration, respectively, supporting the relevance of these regulatory pathways ^21,22^ . However, our analyses do not establish that suppression of any individual transcription factor is responsible for the observed mitochondrial abnormalities. Similarly, the reduction in TFAM and mitochondrial DNA abundance, together with structural and functional changes, supports widespread mitochondrial remodeling but does not resolve the relative contributions of altered mitochondrial biogenesis, turnover, and quality control. Further mechanistic studies will be required to determine how these pathways interact and whether specific components can be selectively restored.

The redox findings suggest compartment-specific remodeling in HFrEF endothelial cells. Although total intracellular oxidant-sensitive fluorescence did not differ significantly between groups, mitochondrial ROS was increased, whereas NOX2, NOX4, p47phox phosphorylation, and SOD1 abundance were reduced. Because H2DCFDA is a non-specific probe that does not identify the source of intracellular oxidants, the unchanged fluorescence signal does not establish that overall ROS production is preserved. Instead, these findings suggest altered redox regulation, potentially involving different contributions of mitochondrial and NOX-associated pathways. In parallel, acetylcholine-stimulated nitric oxide production was impaired, eNOS protein abundance was reduced, and inhibitory phosphorylation of eNOS at Thr495 was increased, whereas NOS3 transcript levels and activating phosphorylation at Ser1177 were not significantly altered. This pattern is consistent with impaired nitric oxide signaling involving post-transcriptional regulation, a recognized component of cardiovascular endothelial dysfunction ^7,8,10^.

The cell-survival findings further highlight the distinction between endothelial activation and resilience. Under basal conditions, HFrEF-derived endothelial cells exhibited altered survival characteristics and responded differently to TNF-α compared with healthy cells. Apoptosis tended to increase following TNF-α exposure in healthy endothelial cells but to decrease in HFrEF-derived cells; the significant disease-by-treatment interaction supports a differential response to inflammatory stimulation, although these within-group trends should not be interpreted as independently significant effects. Together with the reduced endothelial representation in engineered cardiac microtissues and reduced myocardial capillary density, these findings suggest impaired endothelial maintenance in HFrEF. The mechanisms underlying this phenotype, including the relative contributions of altered survival, proliferation, and vascular remodeling, require further investigation.

The antioxidant experiments provide a further perspective on the relationship between mitochondrial ROS and endothelial function. MitoTEMPO reduced ROS signals, with statistically significant reductions most evident in HFrEF-derived cells, but did not alter relative mtDNA content or improve capillary-like network formation in HFrEF-derived MCECs. In healthy cells, MitoTEMPO impaired several measures of network formation, suggesting that the functional consequences of redox manipulation differed between the two endothelial groups. These findings do not support a simple model in which reducing mitochondrial oxidative stress is sufficient to restore angiogenic function. Instead, they suggest that redox signaling may have context-dependent effects and that the functional state of HFrEF-derived endothelial cells may not be readily reversed by short-term antioxidant treatment alone. This interpretation is compatible with the broader view that mitochondrial signaling and endothelial metabolism contribute to multiple aspects of endothelial behavior, rather than acting exclusively through cellular energy production ^19,20^ . Whether mitochondrial ROS contributes directly to reduced endothelial persistence, or instead represents one component of a broader maladaptive phenotype, remains to be established. Experiments that selectively manipulate mitochondrial function while measuring endothelial survival, barrier function, and vascular stability will be necessary to distinguish these possibilities.

These observations have potential translational implications. If endothelial proliferation and network formation increase while endothelial persistence and capillary density decline, vascular regenerative strategies may need to address endothelial survival and vessel stabilization alongside angiogenic signaling. Preserving mitochondrial homeostasis, improving redox regulation, maintaining nitric oxide signaling, and supporting vascular stability are potential areas for further investigation. However, our experiments do not establish that targeting mitochondria will restore coronary microvascular integrity in HFrEF or that the abnormalities observed here explain the outcomes of previous clinical trials. They instead provide a rationale for evaluating endothelial persistence, vascular organization, and function in addition to angiogenic activity when developing vascular-directed therapies ^14,15,18,19^ .

In conclusion, primary human coronary microvascular endothelial cells from HFrEF hearts exhibit a persistent phenotype characterized by proliferative and angiogenic activation, mitochondrial remodeling, impaired nitric oxide signaling, and altered responses to cellular stressDespite enhanced network formation in vitro and largely preserved tip-cell programs, HFrEF was associated with reduced endothelial persistence in engineered cardiac microtissues, reduced myocardial capillary density, and increased vessel destabilization signatures. These findings suggest that coronary microvascular dysfunction in HFrEF cannot be understood solely in terms of insufficient angiogenic stimulation. An equally important consideration is whether activated endothelial cells can survive and maintain a stable microvascular network. Endothelial mitochondrial homeostasis and resilience therefore emerge as candidate components of this process and potential areas for future mechanistic and therapeutic investigation.

Our variance partitioning analysis suggested that no single clinical characteristic or pharmacotherapy variable dominated the composite endothelial functional phenotype in this cohort. Disease etiology and vasopressor requirement made comparatively larger independent contributions, while guideline-directed heart failure therapies contributed relatively little. Given the cohort size and the complexity of the clinical variables considered, these findings should not be interpreted as evidence that pharmacotherapy has no effect on endothelial function.

## Limitations

Several limitations should be acknowledged. The cohort was limited by the availability of viable human cardiac tissue, and the HFrEF group comprised patients with advanced end-stage disease undergoing transplantation; the findings may not fully represent earlier disease stages or all HFrEF etiologies. Although primary human MCECs enable direct investigation of coronary microvascular endothelium, culture and expansion may alter endothelial identity and cannot reproduce the full myocardial environment. In vitro network formation does not establish the formation of mature, perfused vessels, and engineered cardiac microtissues do not fully recapitulate the native coronary microcirculation. The histological analyses were also limited by specimen availability, while the transcriptomic analyses relied on datasets derived from distinct cohorts. Finally, although mitochondrial dysfunction, altered survival responses, and endothelial loss occurred together, this study does not establish a causal sequence linking mitochondrial abnormalities to reduced endothelial persistence or vascular destabilization.

## Declaration on the Use of Generative AI

During the preparation of this manuscript, the authors used ChatGPT (OpenAI) to assist with language editing, improving textual clarity, and reviewing consistency between the manuscript text and figure legends. All AI-assisted suggestions were critically reviewed and revised by the authors, who take full responsibility for the accuracy, integrity, and final content of the manuscript.

